# Alpha-Mod: Structure Prediction of Chemically Modified Peptides Using Machine Learning Force Fields

**DOI:** 10.64898/2026.11.28.769872

**Authors:** Varun, Saloni Jain, Naman Kumar Mehta, Gajendra P. S. Raghava

## Abstract

Many peptide-based drugs incorporate chemical modifications to improve their stability, bioavailability, and therapeutic properties. Accurate prediction of the tertiary structures of these modified peptides are therefore essential for rational drug design. However, current structure-prediction methods exhibit significant limitations when handling non-canonical amino acids (NCAAs) or exotic chemical modifications. While AlphaFold3 (AF3) supports a broader chemical vocabulary than its predecessor, it remains restricted to a pre-defined set of residues. Conversely, specialized methods like PEPstrMOD2 rely on classical Amber force fields, failing to cover the rapidly expanding, novel chemical space of synthetic therapeutic peptides. Density functional theory (DFT) calculations offer accurate, parameter-free alternatives but are computationally prohibitive for large-scale screening. To bridge this gap, we present Alpha-Mod, an efficient, hybrid framework that couples deep-learning backbone generation with a universal, quantum-accurate Machine Learned Interatomic Potential (MLIP). Alpha-Mod first predicts the native peptide backbone using AlphaFold2 (AF2) or ESMFold, integrates custom chemical modifications via ET-Flow, and subsequently relaxes the modified structure using MACE-OFF23. We benchmarked Alpha-Mod against state-of-the-art methods across three benchmark datasets. On ModPep_257, Alpha-Mod achieved an all-atom Root-Mean-Square Deviation (RMSD) of 4.30 Å, outperforming AF3 (4.89 Å) and PEPstrMOD (5.00 Å), while approaching PEPstrMOD2 (3.83 Å). On ModPep_16, Alpha-Mod achieved an RMSD of 2.87 Å, outperforming PEPstrMOD (5.88 Å) and remaining competitive with PEPstrMOD2 (2.42 Å). Crucially, on the challenging PEPSOLO_23 dataset, Alpha-Mod achieved an RMSD of 6.44 Å, outperforming PEPstrMOD2 (6.53 Å). By eliminating the traditional force-field parameterization bottleneck, Alpha-Mod enables physically rigorous 3D modeling across a broad range of chemically modified linear peptides, including novel alpha-amino-acid-like residues specified by SMILES. The framework is freely available as an open-source repository with an interactive Google Colab notebook at http://github.com/raghavagps/Alpha-Mod, enabling reproducible, browser-based peptide modeling.

**Author’s Biography:**

1. Varun holds an integrated BS-MS degree in Biology from the Indian Institute of Science Education and Research (IISER) Pune, India. He conducted his master’s thesis research as an intern in the Department of Computational Biology at the Indraprastha Institute of Information Technology Delhi (IIIT-Delhi), New Delhi, India, where he worked on developing Alpha-Mod for predicting the tertiary structures of chemically modified peptides.
2. Saloni Jain is currently working as a Ph.D. scholar in Computational Biology in the Department of Computational Biology, Indraprastha Institute of Information Technology, New Delhi, India.
3. Naman Kumar Mehta is currently working as a Ph.D. scholar in Computational Biology in the Department of Computational Biology, Indraprastha Institute of Information Technology, New Delhi, India.
4. Gajendra P. S. Raghava is currently working as a Professor in the Department of Computational Biology, Indraprastha Institute of Information Technology, New Delhi, India.

**Highlights:**

- Alpha-Mod enables accurate tertiary structure prediction for peptides containing NCAAs
- Supports chemically modified linear peptides through SMILES, MAP, or CCD-code input, without a residue-specific parameter library
- Outperforms AlphaFold3 and PEPstrMOD on ModPep_257 (4.30 Å vs 4.89 Å and 5.00 Å RMSD)
- Achieves near-PEPstrMOD2 accuracy without requiring AMBER parameters or DFT calculations
- MACE-OFF23 MLIP refinement reduces steric clashes and improves stereochemical quality

## 1. Introduction

Peptides are oligomers of amino acids characterized by a chain length of less than 50 residues, although there is no rigid definition for this limit (Timmons and Hewage 2021; Zhu et al. 2025; Rettie et al. 2025). The biological function of peptides depends on their three-dimensional structure, which makes predicting the tertiary structure of peptides one of the fundamental challenges of computational biology (Anfinsen 1973). Unlike proteins, peptides are frequently characterized by poor long-range interactions that lead to high structural flexibility (Vincenzi et al. 2021; Jiang et al. 2023). Peptides have become a promising group of compounds for drug development as an intermediate step between small molecules and large biomolecules (Vlieghe et al. 2010). Due to their intermediate size and backbone flexibility, they possess certain advantages in protein-protein interactions (PPI) modulation as activators or inhibitors (Wang et al. 2022). In particular, chemically modified peptides containing NCAAs are of considerable pharmacological importance, as synthetic modifications enhance metabolic stability, resist enzymatic degradation, and improve pharmacokinetic properties (Lau and Dunn 2017). Consequently, chemically modified peptides represent a growing drug class, with an increasing number approved for clinical use or in active clinical trials (Fosgerau and Hoffmann 2015; Kaspar and Reichert 2013; Wang et al. 2022).

As chemically modified peptides became increasingly important, several methods extended peptide prediction beyond canonical amino acids. PepLook introduced support for D-amino acids and selected non-natural residues through stochastic conformational sampling (Thomas et al. 2009). PEPstrMOD (Singh et al. 2015) and, more recently, PEPstrMOD2 expanded molecular dynamics-based prediction by integrating extensive AMBER parameter libraries for NCAAs, post-translational modifications (PTMs), terminal modifications, cyclic peptides, and D-amino acids (Jain et al. 2026). In addition to these specialized frameworks, several DL methods have been developed to address the unique challenges of cyclic and modified peptides. APPTEST utilized distance and dihedral angle restraints with simulated annealing for cyclic and linear natural peptides (Timmons and Hewage 2021). AF3 advanced the field with a diffusion-based architecture that substantially improved accuracy for biomolecular complexes including proteins, nucleic acids, small molecules, ions, and modified residues (Abramson et al. 2024). However, AF3 supports only a predefined set of PTM modifications, limiting its applicability to the broader chemical space of therapeutic peptide modifications. HighFold and its successors HighFold2 and HighFold3 introduced specialized encodings for head-to-tail cyclization, disulfide bonding, and atom-level residue representation, enabling accurate modeling of cyclic peptides containing NCAAs (Zhang et al. 2024; Zhu et al. 2025; Cao et al. 2025). NCPepFold was specifically designed for cyclic peptides with NCAAs using cyclic positional encoding and multigranular representations (Mao et al. 2025). AfCycDesign employed AF2-based models with cyclic positional encoding for cyclic peptide scaffold prediction and design (Rettie et al. 2025). Beyond peptide-specific tools, broader biomolecular modeling frameworks have also expanded their scope. RoseTTAFold All-Atom extended DL-based modeling to assemblies including proteins, nucleic acids, small molecules, metals, and covalent modifications. Currently it requires the users to represent NCAAs as separate small molecules and manually define covalent bonds and chirality (Krishna et al. 2024). OpenFold series provided open-source implementations for protein-ligand and nucleic acid complexes (Ahdritz et al. 2024; Kilroy 2025), while Boltz-1 achieved AF3-level accuracy for biomolecular complex prediction (Wohlwend et al. 2025). HighRelax introduced a physics-based refinement protocol with expanded AMBER parameters covering 139 NCAAs, but functions solely as a refinement tool that depends on AF3-generated structures, inheriting AF3’s limitation of supporting only predefined PTMs (Cao et al. 2026). Despite these advances, many existing methods remain focused on specific classes of cyclic or modified peptides and do not provide broad support for the diverse range of chemical modifications encountered in modern peptide therapeutics. Critically, existing methods are generally limited by predefined residue vocabularies, modification libraries, or supported chemical domains. Alpha-Mod extends this capability by accepting user-defined SMILES for many alpha-amino-acid-like modified residues.

Beyond the challenge of parameter availability, the choice of energy model for structure refinement presents a second fundamental limitation. Classical additive force fields such as AMBER and CHARMM, while computationally efficient, rely on fixed partial charges and pairwise additive potentials. Conversely, DFT offers a parameter-free, quantum-accurate alternative but is computationally inefficient for routine peptide modeling. MLIPs provide an efficient yet accurate middle ground by learning potential energy surfaces directly from quantum mechanical data (Feng et al. 2025). Among universal MLIPs, MACE-OFF23 has been independently benchmarked against ANI and Orb, demonstrating the closest agreement with high-level QM reference data <u>(Kovács et al. 2025; Feng et al. 2025)</u>.

To address these limitations, we present Alpha-Mod, a hybrid modeling paradigm for predicting the tertiary structures of chemically modified peptides. Alpha-Mod leverages AF2 or ESMFold for predicting the peptide backbone, while ET-Flow (Hassan et al. 2024) generates low-energy NCAA conformations directly from SMILES strings using flow matching (Lipman et al. 2022). The modules are combined via reference atom superimposition through the Kabsch algorithm, followed by energy minimization using MACE-OFF23 (Kovács et al. 2025) - chosen for its superior accuracy among universal MLIPs - to reduce steric clashes without requiring predefined parameters or DFT calculations. This decoupled approach allows Alpha-Mod to support many novel alpha-amino-acid-like residues supplied as SMILES, subject to successful conformer generation, peptide-backbone identification, and MACE-OFF23 element coverage.

## 2. Methods

### 2.1 Alpha-Mod Pipeline

Alpha-Mod is a modular hybrid framework for predicting the three-dimensional structures of chemically modified peptides containing NCAAs. Unlike other algorithms where the NCAA-modified peptide was treated as one prediction task, the workflow of the Alpha-Mod algorithm is split into five consecutive steps, where the geometry of peptide backbone and NCAA conformations are predicted independently before being assembled into an integrated structure (Figure 1). This strategy eliminates the need for model retraining and residue-specific force-field parameterization.

**Figure 1:**
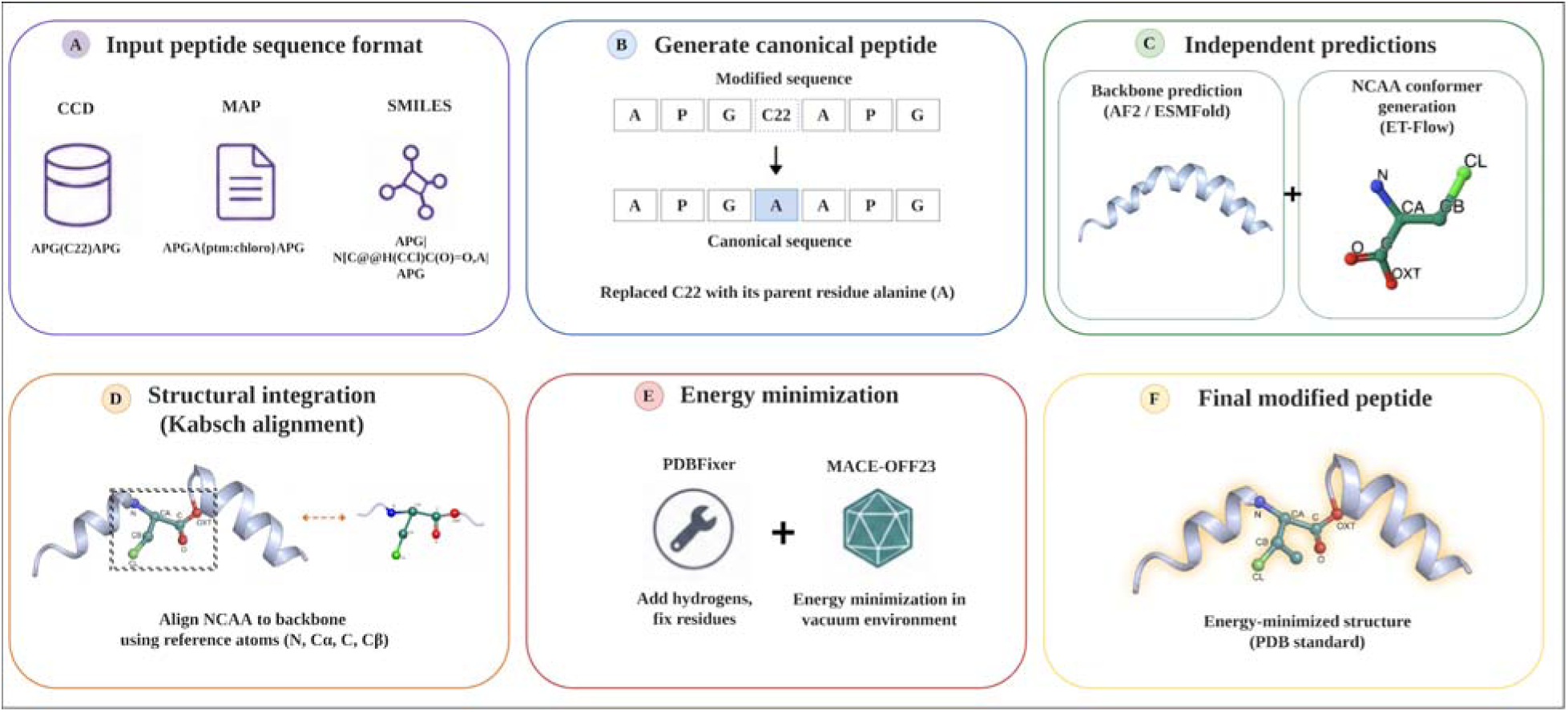
Pipeline to generate the structure of a chemically modified peptide

#### 2.1.1 Input Parsing and Scaffolding

The input peptide sequence is accepted in three formats: legacy CCD three-letter code format (e.g., APG(C22)APG) or MAP format (e.g., APGA{ptm:chloro}APG; (Shendre et al. 2025)). To support previously unseen modifications, Alpha-Mod also accepts a third input format consisting of three pipe-delimited fields: (i) the canonical sequence preceding the novel residue, in one-letter code; (ii) the SMILES string of the NCAA together with the one-letter code of its parent canonical CAA, separated by a comma; and (iii) the canonical sequence following the novel residue, in one-letter code. For example, in APG|N[C@@H](CCl)C(O)=O,A|APG, the residue defined by the SMILES string N[C@@H](CCl)C(O)=O whose parent canonical residue is Alanine (A), is inserted between the flanking segments APG and APG.

#### 2.1.2 Global Backbone Prediction

The canonical sequence is submitted to AF2 for structural prediction, implemented locally through the ColabFold batch interface, which provides an efficient implementation of AF2. MSAs are generated using the MMseqs2 API (mmseqs2_uniref_env) (Mirdita et al. 2022). Five candidate structures are generated, and the highest-ranked unrelaxed model is selected for downstream processing. If MSA generation fails, the pipeline automatically falls back to single-sequence prediction mode. When AF2 fails entirely, the pipeline falls back to ESMFold (Lin et al. 2023) via the public ESM Atlas API.

#### 2.1.3 Local Conformer Generation

In parallel, each NCAA is resolved to a canonical SMILES string according to its input format. For residues specified by a PDB three-letter code or in MAP format, the corresponding SMILES string is retrieved from the CCD (Westbrook et al. 2015). For residues specified in the hybrid SMILES format, the SMILES string is taken directly from the user-provided input, requiring no CCD lookup. Regardless of the input format, the resulting SMILES representation is supplied to ET-Flow (Hassan et al. 2024), which generates a three-dimensional conformer using equivariant flow matching.

#### 2.1.4 Structural Integration

The backbone structure predicted by AF2 or ESMFold and the NCAA conformer generated by ET-Flow are integrated through atom correspondence followed by rigid-body alignment. For residues obtained from the CCD or MAP notation, standard PDB atom names provide the required correspondence. For novel SMILES-defined residues, atom correspondence with the specified canonical parent residue is first determined using a maximum common substructure (MCS) search. Because symmetric or chemically equivalent atoms can produce more than one valid MCS mapping, all valid mappings are examined rather than selecting the first mapping arbitrarily. A parent-residue atom name is transferred to an NCAA atom only when the same correspondence is retained consistently across the valid mappings. Atoms whose correspondence remains ambiguous retain deterministic generic names such as C1, C2, or H1.

If the global MCS search does not produce a mapping containing the complete peptide backbone, Alpha-Mod uses a deterministic connectivity-based fallback to identify the peptide nitrogen (N), alpha carbon (Cα), carbonyl carbon (C), and carbonyl oxygen (O) directly from the NCAA molecular graph. The first side-chain carbon (Cβ) is assigned only when its correspondence is unambiguous. The common anchor atoms: N, Cα, C, and, when available, Cβ are then used to calculate the optimal rotation and translation using the Kabsch algorithm (Kabsch 1976). The resulting transformation is applied to the entire NCAA conformer. Figure 2 illustrates the atom-correspondence and rigid-body alignment stages after the anchor set has been established. Following alignment, the parent canonical residue is replaced by the aligned NCAA conformer to produce the integrated peptide structure.

**Figure 2:**
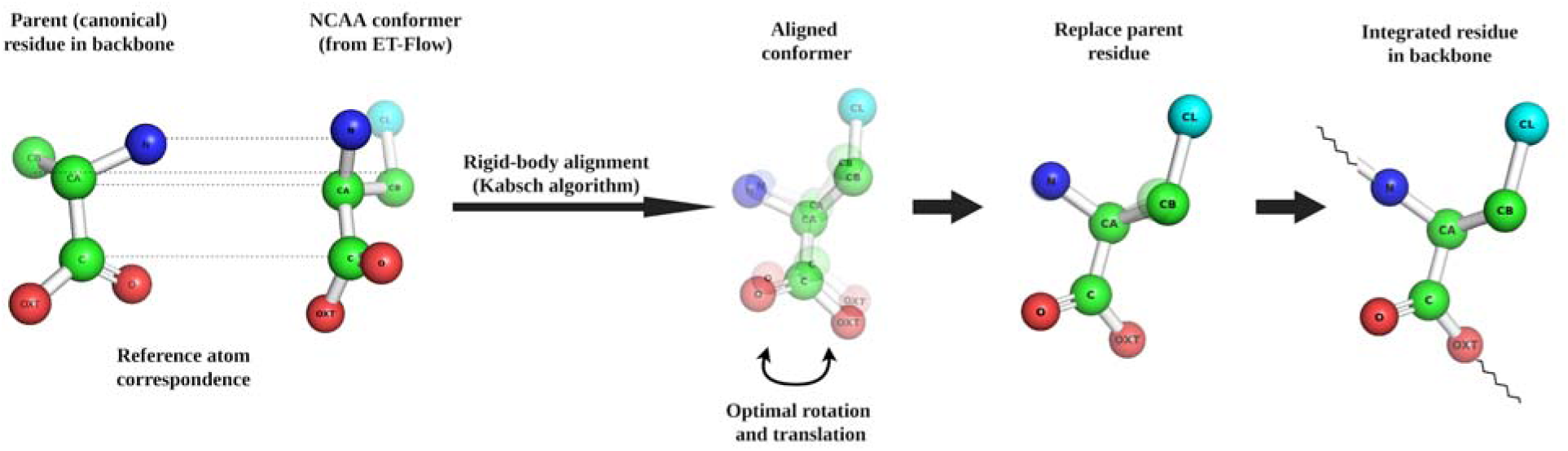
Structural integration of NCAA conformer into AF2/ESMFold-generated peptide backbone via Kabsch alignment.

#### 2.1.5 Energy Minimization

The structural integration process may generate geometric distortions locally, such as steric clashes and unfavorable bond angles at the interface between the computationally modeled peptide backbone and the incorporated NCAA. To address the resulting artifacts, the final structure is subjected to energy minimization through the use of the MACE-OFF23 (Kovács et al. 2025) force field, which was developed by training on the quantum mechanics data of SPICE (Eastman et al. 2023). Unlike conventional molecular mechanics approaches, MACE-OFF23 does not require residue-specific force-field parameters for supported elements and chemical environments. This enables refinement of many modified residues while retaining explicit failure reporting when a residue lies outside the model’s supported chemical domain.

Prior to minimization, hydrogen atoms are added to CAA residues at physiological pH using PDBFixer (Eastman et al. 2017); while NCAA residues retain the explicit hydrogen atoms generated during ET-Flow conformer prediction. Energy minimization is performed in vacuum using the MACE-OFF23(M) model with the L-BFGS optimizer in double-precision (float64) arithmetic. Optimization proceeds until the maximum atomic force falls below 0.1 eV Å^-1^ or a maximum of 2,000 optimization steps is reached. Structures that do not satisfy the convergence criterion within the allotted iterations are retained using the final optimization step. Finally, the minimized coordinates are reformatted to preserve chain identifiers and standard PDB atom naming conventions for downstream structural analysis and benchmarking. Optimization proceeds until the maximum atomic force falls below 0.1 eV Å^-1^ or 2,000 optimization steps are completed. Structures satisfying the force criterion are classified as converged. Structures reaching 2,000 steps without satisfying the criterion are classified as max_steps and retained separately. Pipeline or minimization errors are classified as failed and recorded with diagnostic logs. Output structures retain standard names for identified backbone atoms and deterministic generic names for unresolved atoms in novel residues.

### 2.2 Benchmarking

Alpha-Mod was evaluated against AF3, PEPstrMOD, and PEPstrMOD2 on the datasets described in Section 2.3 wherever direct comparison was possible. All Alpha-Mod structures were generated using the workflow described in Section 2.1. AF3 structures were generated in this study using the publicly available AlphaFold Server under its default prediction settings. Alpha-Mod and AF3 structures were evaluated using the common analysis procedure described in Section 2.4.

The PEPstrMOD and PEPstrMOD2 comparisons were obtained from two sources. Published aggregate results for ModPep_257 and ModPep_16 were extracted from the supplementary materials accompanying the respective methods, with solvent environment and simulation protocol reported separately. In addition, PEPstrMOD2 structures were generated in this study using its vacuum, post-minimization setting for ModPep_257, ModPep_16, and PEPSOLO_23. These structures were evaluated using the same analysis pipeline used for Alpha-Mod and AF3, allowing calculation of NCAA-RMSD and secondary-structure recovery metrics that were unavailable from the published aggregate results. PEPstrMOD prediction structures were not publicly available and were therefore compared only using metrics reported in its supplementary material.

### 2.3 Datasets

Three datasets were used to evaluate the performance of Alpha-Mod: ModPep_257, ModPep_16, and PEPSOLO_23. The dataset construction and curation procedures are described below.

#### 2.3.1 ModPep_257

The primary benchmark was derived from the ModPep_501 dataset published by Singh et al., which comprises 501 chemically modified peptide chains extracted from the Protein Data Bank (PDB) (Singh et al. 2015). The dataset includes isolated peptide chains as well as peptides co-crystallized with proteins, nucleic acids, or other peptides. To enable direct comparison with AF3, a subset of 257 peptides was generated by retaining only complete peptide chains (excluding internal protein fragments) containing PTMs supported by the AF3 web server. The complete list of peptides, sequences, and their specific modifications is provided in Supplementary Table S1.

#### 2.3.2 ModPep_16

ModPep_16 is a 16-peptide subset of ModPep_501, curated by Singh et al. to contain only peptides with high regular secondary structure content (helix + strand ≥ 60%), enabling evaluation of method performance on well-structured peptides (Supplementary Table S2) (Singh et al. 2015). Comparison was restricted to PEPstrMOD and PEPstrMOD2, as several NCAAs in this dataset are not supported by the AF3 web server.

#### 2.3.3 PEPSOLO_23

PEPSOLO_23 is a newly curated dataset of 23 single-chain modified peptides from the RCSB PDB, designed to evaluate Alpha-Mod on isolated peptide structures free from crystal contacts or macromolecular complex effects. The initial pool was constructed by querying RCSB for PDB entries containing a single peptide chain of 5-60 residues, yielding 3,628 candidate entries. Successive filtering steps removed entries containing only CAA, non-linear (cyclic) peptides, and entries containing NCAAs not supported by the AF3 web server. The filtering pipeline is summarized in Figure 3. The final dataset comprises 23 PDB entries with sequence lengths ranging from 6 to 45 residues (Supplementary Table S3).

**Figure 3:**
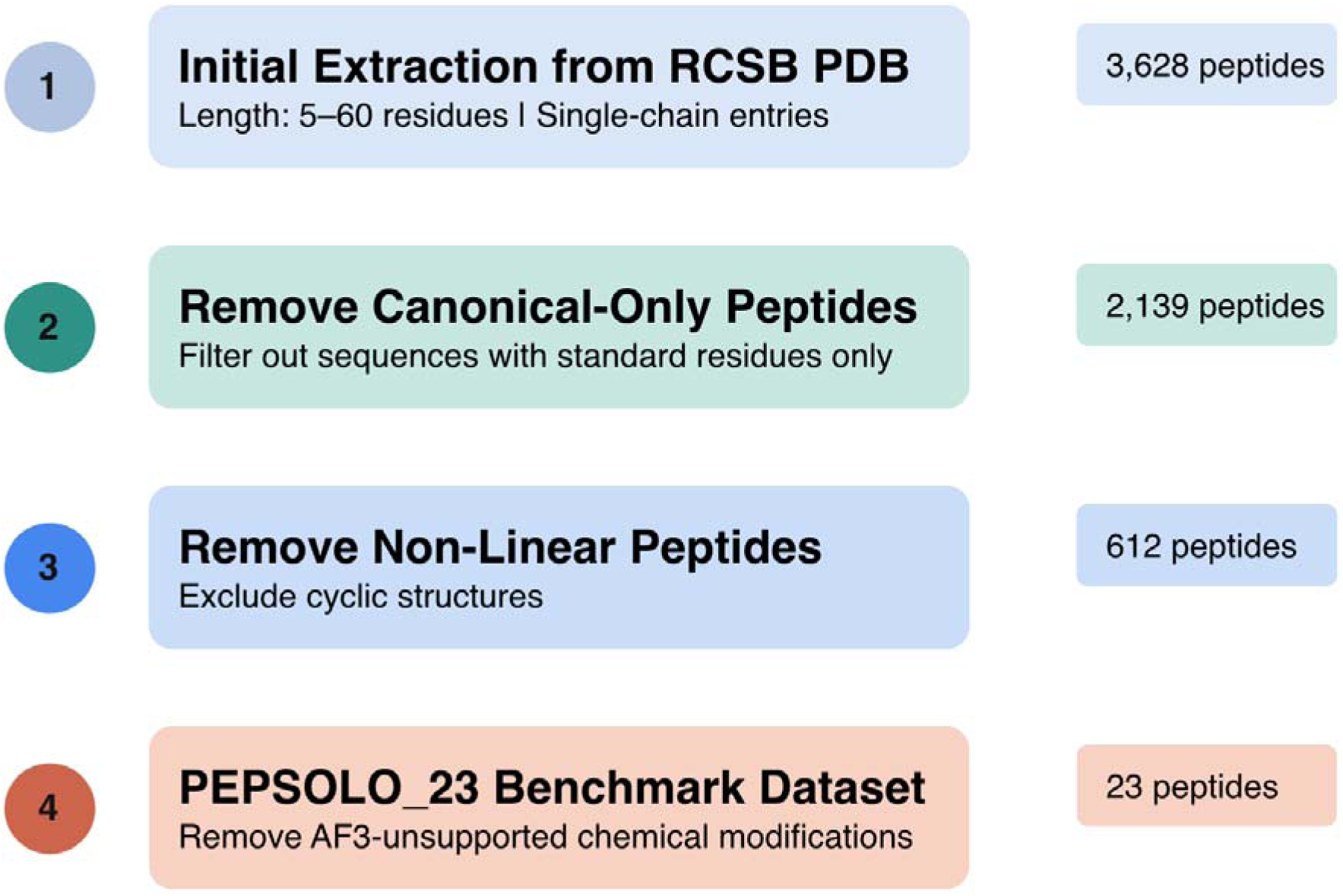
Sequential filtering steps applied to RCSB PDB entries during curation of the PEPSOLO_23 dataset

### 2.4 Evaluation Metrics

#### 2.4.1 RMSD Metrics

Structural accuracy was assessed using four complementary RMSD-based metrics. All metrics were computed after removal of hydrogen atoms, as hydrogen positions carry high uncertainty in experimental structures. Structural superimposition and RMSD calculations were performed using PyMOL version 3.1.0 (Delano 2002).

Cα-RMSD measures the deviation of alpha-carbon positions and is the primary global fold accuracy metric. Backbone RMSD includes four main-chain atoms per residue (N, Cα, C, O) and captures peptide bond geometry and backbone orientation - particularly informative for evaluating the stitching and energy minimization steps. All-atom RMSD includes all non-hydrogen heavy atoms, providing the most comprehensive assessment encompassing both backbone accuracy and side-chain placement. For these three metrics, superimposition was performed using PyMOL’s iterative alignment algorithm, consistent with the approach used in PEPstrMOD.

RMSD UNAA (unnatural amino acid) is a local metric assessing the accuracy of each NCAA specifically. For each NCAA residue, all polymer atoms within 10 Å of the modification centroid (excluding the NCAA itself) in the reference structure are used as anchor points for a rigid Kabsch alignment (without outlier rejection) between predicted and reference structures. Only the NCAA non-hydrogen heavy atoms are then used to compute the RMSD. Alternative location (AltLoc) atoms in reference structures are handled by retaining only the first occurrence. When a peptide contains multiple NCAAs, per-residue RMSD values are averaged.

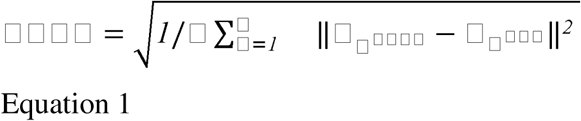

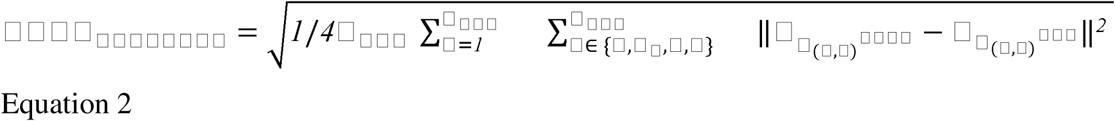

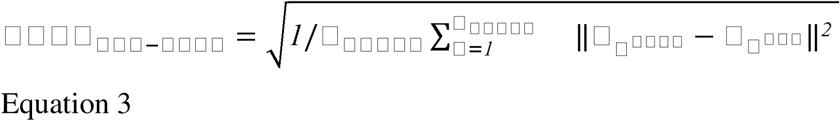

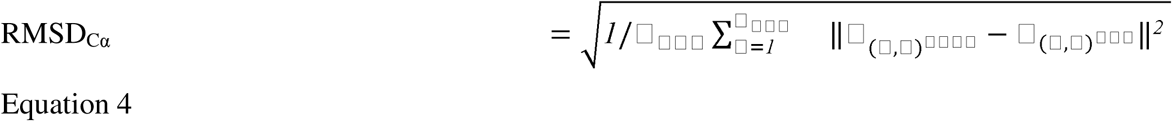

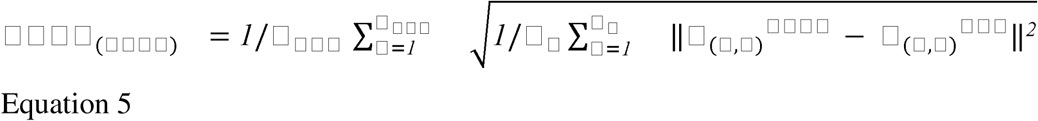

#### 2.4.2 Secondary Structure Metrics

Secondary structure states were assigned to both predicted and reference structures using DSSP (Kabsch and Sander 1983), which classifies each residue into one of eight states: α-helix (H), 3_10_-helix (G), π-helix (I), extended strand (E), isolated β-bridge (B), turn (T), bend (S), and coil (C). The Q8 metric reports the fraction of residues with matching eight-state secondary structure assignments between predicted and reference structures. The Q3 metric maps the eight states to three categories: Helix (H, G, I), Strand (E, B), and Coil (T, S, C) and reports agreement at this coarser resolution. Both metrics are expressed as percentages.

#### 2.4.3 Evaluation of Energy Minimization

The contribution of MACE-OFF23 energy minimization was evaluated through three complementary analyses. First, structural accuracy metrics (Cα-RMSD, backbone RMSD, all-atom RMSD, and RMSD UNAA) were computed separately for the subset of structures that converged during minimization. Second, stereochemical quality metrics from MolProbity (Williams et al. 2018) - including composite MolProbity score, clashscore, and Ramachandran analysis - were computed before and after minimization for all three datasets. Third, structural drift between the pre- and post-minimization structures was quantified as the heavy-atom RMSD (all non-hydrogen atoms) computed independently of the experimental reference. Results are reported separately for converged structures and for all structures, including those that did not converge. For the modification-association analysis, the three datasets were pooled and repeated PDB-chain targets were counted once, yielding 286 distinct targets. Repeated targets had matching listed sequences, modification-type membership, and convergence classifications. Each target contributed once per modification type, regardless of how many residues of that type it contained. Two-sided Fisher’s exact tests compared convergence outcomes between targets containing each modification and targets without that modification. Holm correction was applied across all 19 modification types. Figure 4B displays modification types represented by at least 10 targets, while Supplementary Table S16 reports all tests. In Figure 4A, points represent individual peptide results, violin widths indicate estimated density, boxes span the 25th–75th percentiles, and central lines indicate medians. Whiskers extend to the most extreme observations within 1.5 times the interquartile range of the box. All available results are shown, including non-converged Alpha-Mod runs. Figure 5 presents empirical cumulative distribution functions (ECDFs) for converged structures with valid paired pre- and post-minimization measurements. At each score, the ECDF gives the fraction of structures with values at or below that score; dotted horizontal lines mark a cumulative probability of 0.5. Lower MolProbity scores and clashscores indicate better stereochemical quality. Tables 6 and 7 report arithmetic means, whereas Section 3.4.2 also reports medians for the converged paired subsets shown in Figure 5.

**Figure 4.**
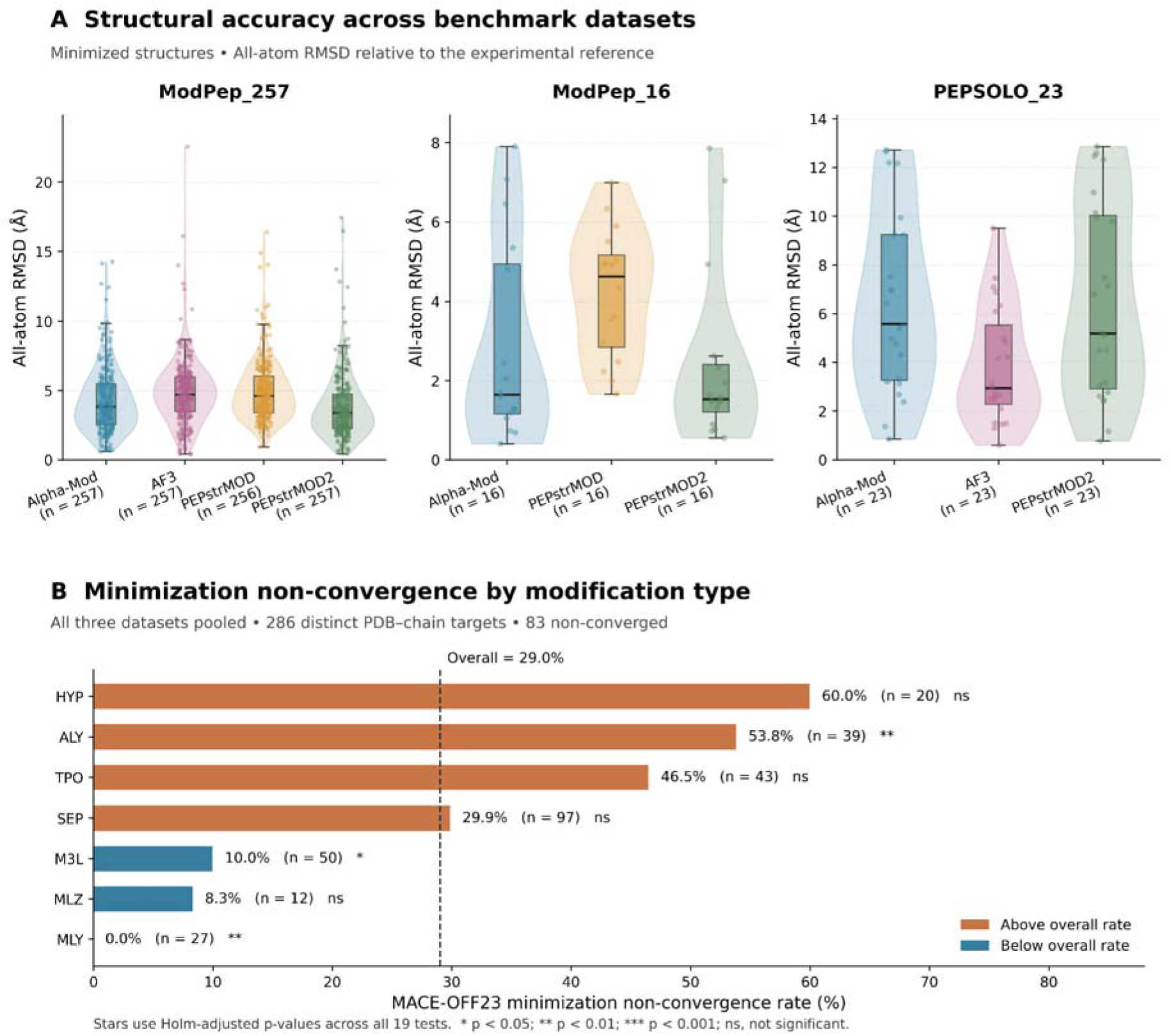
(A) All-atom RMSD across benchmark datasets, including non-converged Alpha-Mod runs. (B) MACE-OFF23 non-convergence by modification type among 286 distinct targets (types with n ≥ 10 shown). See Section 2.4.3 for statistical methods.

**Figure 5.**
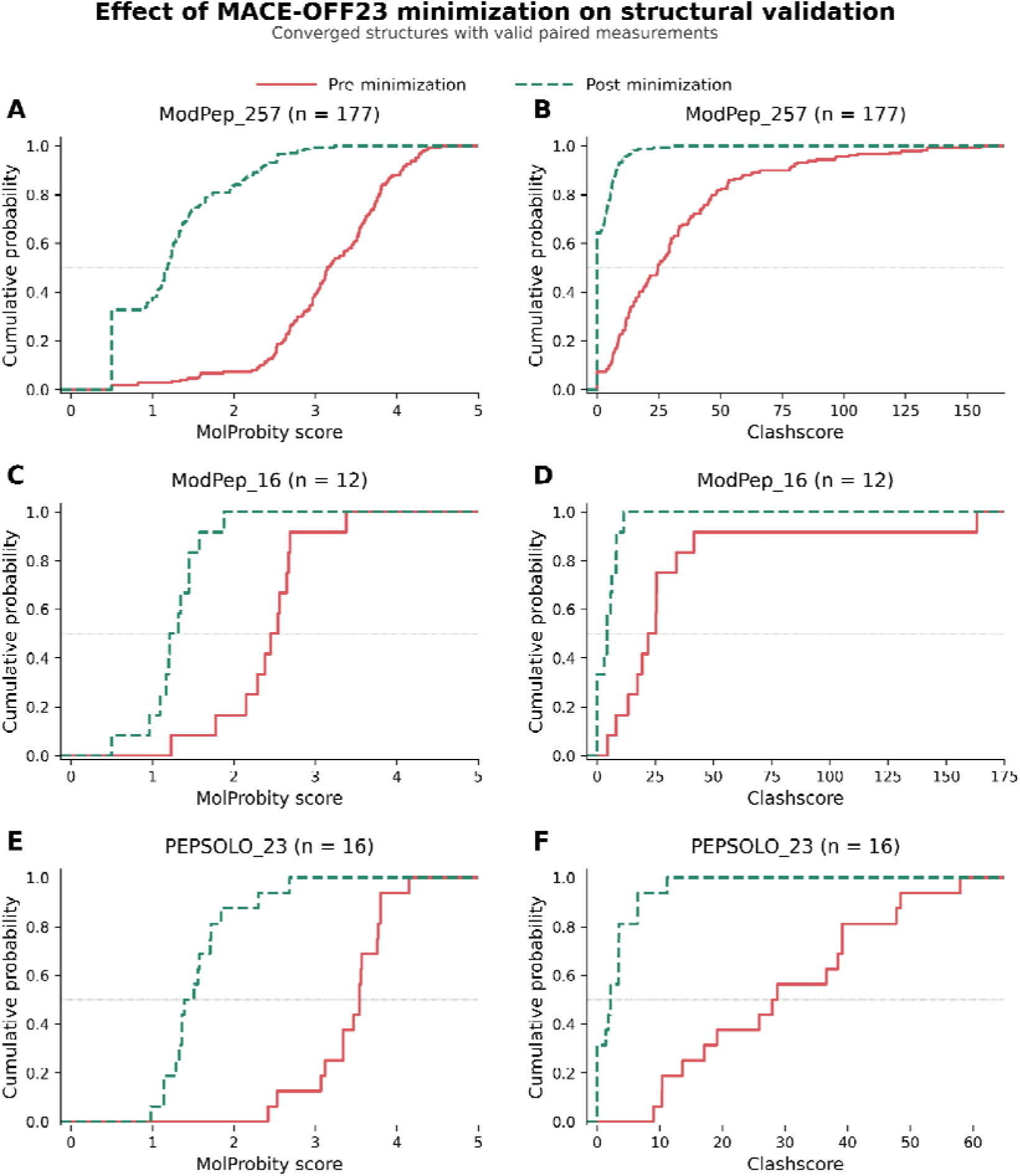
Empirical cumulative distributions of MolProbity scores (A, C, E) and clashscores (B, D, F) before and after MACE-OFF23 minimization in converged structures with valid paired measurements. Lower scores indicate better stereochemical quality.

## 3. Results

### 3.1 Benchmarking on ModPep_257

Alpha-Mod was benchmarked against AF3, PEPstrMOD and PEPstrMOD2 on the ModPep_257 dataset (n = 257). Alpha-Mod achieved a mean Cα-RMSD of 3.65 Å, backbone RMSD of 3.35 Å, all-atom RMSD of 4.30 Å, and RMSD UNAA of 6.64 Å in vacuum-minimised conditions. AF3 achieved a mean Cα-RMSD of 4.07 Å, backbone RMSD of 3.80 Å, all-atom RMSD of 4.89 Å, and RMSD UNAA of 6.82 Å. PEPstrMOD minimized structure achieved a mean Cα-RMSD of 4.12 Å, backbone RMSD of 3.90 Å, and all-atom RMSD of 5.00 Å in vacuum environment.

For PEPstrMOD2, we report two sets of values. The first is taken directly from the PEPstrMOD2 supplementary: 100 ps MD simulation in a hydrophilic (explicit solvent) environment with AF2 as the base model, achieved a mean Cα-RMSD of 3.34 Å, backbone RMSD of 3.13 Å, and all-atom RMSD of 4.22 Å and post minimisation in a hydrophilic environment, these improved to 3.29 Å, 3.08 Å, and 3.94 Å respectively.

Neither the original PEPstrMOD nor PEPstrMOD2 publication reports RMSD UNAA, and the predicted structures were not made publicly available, so this metric could not be extracted from their published data. To obtain it, we ran the PEPstrMOD2 platform ourselves on the ModPep_257 dataset using its vacuum-environment, post-minimization setting, generated the predicted structures, and computed all RMSD metrics including RMSD_UNAA using our own evaluation pipeline. This self-generated vacuum-environment run achieved a mean Cα-RMSD of 3.28 Å, backbone RMSD of 2.98 Å, all-atom RMSD of 3.83 Å, and RMSD_UNAA of 4.84 Å. All the Results for ModPep_257 dataset are summarized in Table 1.

**Table 1.** Structural accuracy metrics for Alpha-Mod, PEPstrMOD, PEPstrMOD2 and AF3 on the ModPep_257 dataset.

| **Method** | **All-Atom RMSD (Å)** | **Backbone RMSD (Å)** | **Cα-RMSD (Å)** | **RMSD UNAA (Å)** |
|---|---|---|---|---|
| Alpha-Mod | 4.30 | 3.35 | 3.65 | 6.64 |
| PEPstrMOD | 5.00 | 3.90 | 4.12 | — |
| AF3 | 4.89 | 3.80 | 4.07 | 6.82 |
| PEPstrMOD2 | 3.83 | 2.98 | 3.28 | 4.84 |

***Cα: C-alpha, UNAA : Unnatural Amino acid***

Secondary structure recovery was assessed using DSSP-derived Q3 and Q8 scores. Alpha-Mod achieved a mean Q3 of 95.44% and Q8 of 64.02%, substantially outperforming AF3 (Q3: 74.12%; Q8: 41.41%). Secondary structure metrics could not be computed for PEPstrMOD as predicted structures were not made available in the supplementary and PEPstrMOD2 under vacuum minimization achieved a mean Q3 of 93.73% and Q8 of 62.54%. Results are summarized in Table 2. Detailed per-peptide structural accuracy and secondary structure recovery metrics data are available in Supplementary Tables S4 and S5.

**Table 2.** Secondary structure recovery metrics for Alpha-Mod, AF3 and PEPstrMOD2 on the ModPep_257 dataset.

| **Method** | **Q3 Mean (%)** | **Q8 Mean (%)** |
|---|---|---|
| Alpha-Mod | 95.44 | 64.02 |
| PEPstrMOD2 | 93.73 | 62.54 |
| AF3 | 74.12 | 41.41 |

### 3.2 Benchmarking on ModPep_16

Alpha-Mod was benchmarked against PEPstrMOD and PEPstrMOD2 on the ModPep_16 dataset (n = 16), a subset filtered for high regular secondary structure content (≥60% helix and strand). AF3 was not evaluated on this dataset because the web server does not support all NCAAs. Alpha-Mod achieved a mean Cα-RMSD of 2.40 Å, backbone RMSD of 2.13 Å, all-atom RMSD of 2.87 Å, and RMSD UNAA of 5.78 Å in vacuum and minimized conditions.

For PEPstrMOD, we report two sets of values. The first is taken directly from the PEPstrMOD supplementary: 1000 ps MD simulation in a hydrophilic (explicit solvent) environment achieved a mean Cα-RMSD of 4.36 Å, backbone RMSD of 4.15 Å, and all-atom RMSD of 5.49 Å and post minimisation in a hydrophilic environment, achieved 4.84 Å, 4.73 Å, and 5.91 Å, respectively. The second set of data is for a 1000 ps MD simulation in a vacuum environment, in which PEPstrMOD achieved a mean Cα-RMSD of 4.48 Å, backbone RMSD of 4.21 Å, and all-atom RMSD of 5.59 Å and post minimisation in a vacuum environment, achieved 4.78 Å, 4.67 Å, and 5.88 Å respectively.

For PEPstrMOD2, we report two sets of values. The first is taken directly from the PEPstrMOD2 supplementary: 1000 ps MD simulation in a hydrophilic (explicit solvent) environment with AF2 as the base model, achieved a mean Cα-RMSD of 2.07 Å, backbone RMSD of 1.75 Å, and all-atom RMSD of 2.50 Å and post minimisation in a hydrophilic environment, achieved 1.99 Å,

1.73 Å, and 2.43 Å, respectively. The second set of data is for a 1000 ps MD simulation in a vacuum environment, in which PEPstrMOD2 achieved a mean Cα-RMSD of 3.60 Å, backbone RMSD of 3.39 Å, and all-atom RMSD of 4.09 Å and post minimisation in a vacuum environment, achieved 1.78 Å, 1.66 Å, 2.42 Å and 3.86 Å for RMSD UNAA respectively. Results are summarized in Table 3.

**Table 3.** Structural accuracy metrics for Alpha-Mod, PEPstrMOD and PEPstrMOD2 on the ModPep_16 dataset.

| **Method** | **All-Atom RMSD (Å)** | **Backbone RMSD (Å)** | **Cα-RMSD (Å)** | **RMSD UNAA (Å)** |
|---|---|---|---|---|
| Alpha-Mod | 2.87 | 2.13 | 2.40 | 5.78 |
| PEPstrMOD | 5.88 | 4.67 | 4.78 | — |
| PEPstrMOD2 | 2.42 | 1.66 | 1.78 | 3.86 |

Secondary structure recovery on ModPep_16 yielded a mean Q3 score of 70.60% and a mean Q8 score of 65.24% for Alpha-Mod and PEPstrMOD2 yielded a mean Q3 score of 72.48% and a mean Q8 score of 67.67%. Corresponding secondary structure recovery metrics could not be computed for PEPstrMOD because secondary structure assignments were not available for its predicted models. Detailed per-peptide performance metrics can be found in Supplementary Tables S6 and S7.

### 3.3 Benchmarking on PEPSOLO_23

Alpha-Mod was benchmarked against AF3 and PEPstrMOD2 on the PEPSOLO_23 dataset (n = 23). PEPstrMOD was not evaluated on this dataset, as it does not support all NCAAs present. Alpha-Mod achieved a mean Cα-RMSD of 5.66 Å, backbone RMSD of 5.59 Å, all-atom RMSD of 6.44 Å, and RMSD UNAA of 6.11 Å in vacuum-minimized conditions. AF3 achieved a mean Cα-RMSD of 3.35 Å, backbone RMSD of 3.26 Å, all-atom RMSD of 3.87 Å, and RMSD UNAA of 3.82 Å. PEPstrMOD2 achieved a mean Cα-RMSD of 5.82 Å, backbone RMSD of 5.58 Å, all-atom RMSD of 6.53 Å, and RMSD UNAA of 4.68 Å. Results are summarized in Table 4.

**Table 4.**
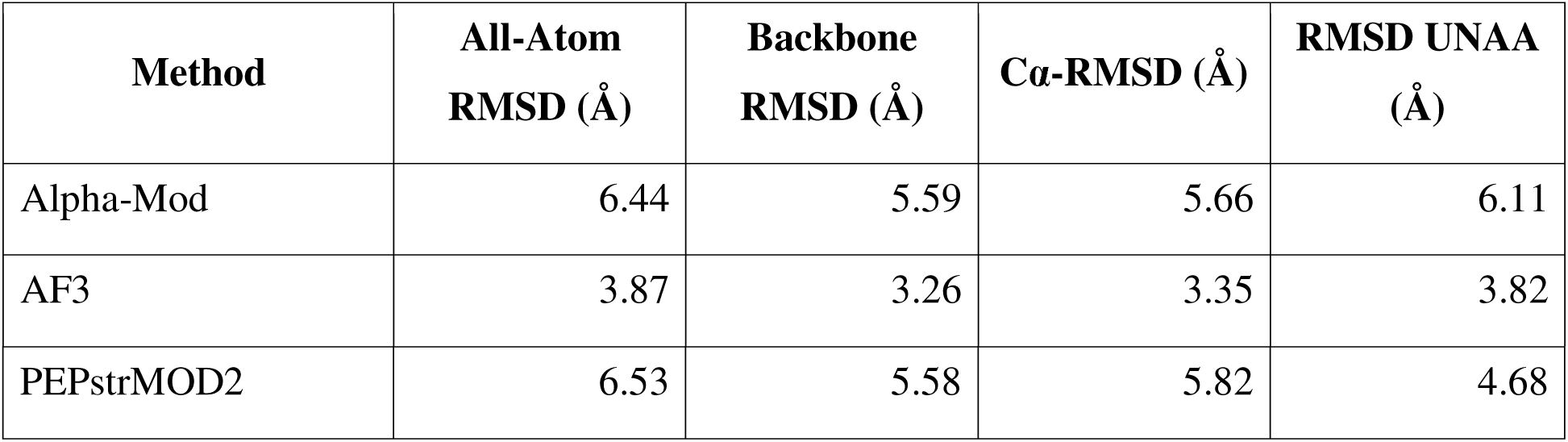
Structural accuracy metrics for Alpha-Mod, AF3 and PEPstrMOD2 on the PEPSOLO_23 dataset.

On the PEPSOLO_23 dataset, Alpha-Mod achieved a mean Q3 secondary structure recovery of 79.02% and a mean Q8 recovery of 39.85%. AF3 achieved higher recovery rates, with a mean Q3 of 83.98% and a mean Q8 of 54.34%. PEPstrMOD2 achieved higher recovery rates, with a mean Q3 of 81.02% and a mean Q8 of 44.18%. Detailed per-peptide performance metrics are provided in Supplementary Tables S8 and S9.

### 3.4 Effect of Energy Minimization

#### 3.4.1 Structural Accuracy of Converged Structures

Structural accuracy metrics were computed separately for structures that converged during MACE-OFF23 minimization. Results are summarized in Table 5. On ModPep_257, 180 of 257 structures converged (70.0%). The converged-only means were: Cα-RMSD 3.05 Å, backbone RMSD 2.72 Å, all-atom RMSD 3.70 Å, and RMSD UNAA 5.13 Å, compared to full-dataset means of 3.65 Å, 3.35 Å, 4.30 Å, and 6.64 Å, respectively. On the ModPep_16 dataset, 12 of 16 structures converged (75.0%), with converged-only means of 1.38 Å, 1.10 Å, 1.79 Å, and 3.90 Å. On PEPSOLO_23, 17 of 23 structures converged (73.9%), with converged-only means of 5.41 Å, 5.27 Å, 6.09 Å, and 5.27 Å.

**Table 5.**
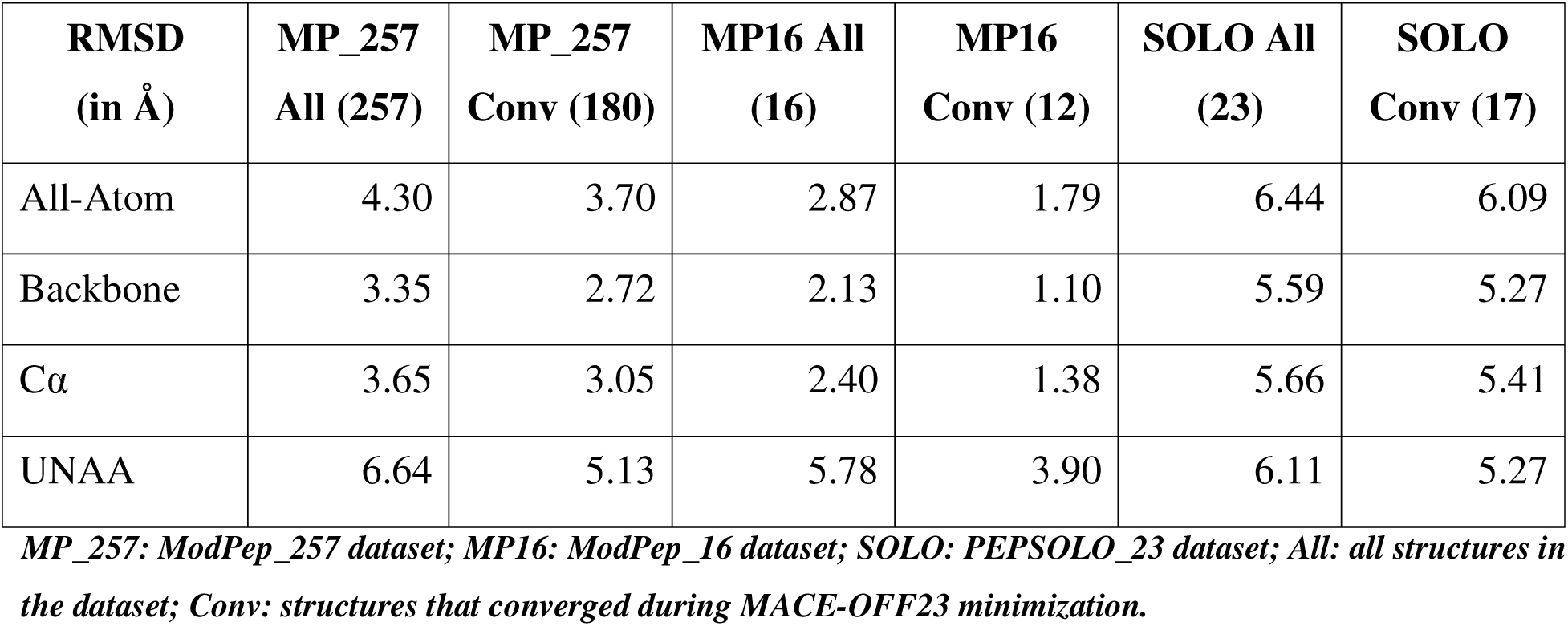
Alpha-Mod structural accuracy for all structures versus converged structures only across all three datasets.

#### 3.4.2 Stereochemical Quality

MolProbity stereochemical quality metrics were computed on pre- and post-minimization structures for all three datasets. For converged structures with valid paired pre- and post-minimization measurements (Table 6), MACE-OFF23 minimization improved the mean values of all reported metrics across datasets. On ModPep_257 (n = 177), the mean clashscore decreased from 31.73 to 2.51, the MolProbity score improved from 3.14 to 1.23, Ramachandran favored residues increased from 42.63% to 90.30%, and Ramachandran outliers decreased from 32.77% to 1.35%. Similar improvements were observed on ModPep_16 (n = 12; clashscore: 33.34 to 4.31; MolProbity: 2.40 to 1.26; Ramachandran favored: 95.05% to 98.81%; outliers: 2.10% to 0.00%) and PEPSOLO_23 (n = 16; clashscore: 29.35 to 2.84; MolProbity: 3.42 to 1.56; Ramachandran favored: 50.81% to 87.30%; outliers: 34.89% to 2.22%). Figure 5 shows the corresponding score distributions for these converged paired subsets. For ModPep_257 (n = 177), ModPep_16 (n = 12), and PEPSOLO_23 (n = 16), respectively, median MolProbity scores decreased from 3.15 to 1.19, 2.50 to 1.27, and 3.54 to 1.45. Median clashscores decreased from 24.59 to 0.00, 23.67 to 4.25, and 28.36 to 2.15, respectively. When structures from both converged and non-converged minimization runs with valid paired pre- and post-minimization measurements were included (Table 7), post-minimization mean clashscores were elevated by the contribution of structures that did not converge during minimization (ModPep_257: 29.40 to 116.74; ModPep_16: 33.96 to 118.85; PEPSOLO_23: 32.70 to 67.95), underscoring the importance of analyzing converged and non-converged structures separately. However, this pronounced increase was driven by a subset of structures with extreme clashscores. Among all structures with valid paired pre- and post-minimization measurements, including non-converged runs, median clashscores decreased from 20.85 to 0.74 for ModPep_257 (n = 228), from 25.36 to 5.03 for ModPep_16 (n = 14), and from 28.74 to 3.40 for PEPSOLO_23 (n = 19). These populations differ from the converged-only paired subsets shown in Figure 5 (n = 177, 12, and 16, respectively). Thus, while the mean clashscore was strongly influenced by a limited number of high-clashscore structures, the median indicated that the typical structure exhibited substantially improved stereochemical quality following minimization. Complete pre- and post-minimization MolProbity metrics for every individual peptide are available in Supplementary Tables S10-S12.

**Table 6.** Mean MolProbity stereochemical quality metrics for converged structures with valid paired pre- and post-minimization measurements.

| **Metric** | **MP_257 Pre** | **MP_257 Post** | **MP16 Pre** | **MP16 Post** | **SOLO Pre** | **SOLO Post** |
|---|---|---|---|---|---|---|
| n (valid paired) | 177 | 177 | 12 | 12 | 16 | 16 |
| MolProbity Score | 3.14 | 1.23 | 2.40 | 1.26 | 3.42 | 1.56 |
| Clashscore | 31.73 | 2.51 | 33.34 | 4.31 | 29.35 | 2.84 |
| Ramachandran Favored (%) | 42.63 | 90.30 | 95.05 | 98.81 | 50.81 | 87.30 |
| Ramachandran Outlier (%) | 32.77 | 1.35 | 2.10 | 0.00 | 34.89 | 2.22 |

***MP\_257: ModPep\_257 dataset; MP16: ModPep\_16 dataset; SOLO: PEPSOLO\_23 dataset; Pre: before MACE-OFF23 minimization; Post: after MACE-OFF23 minimization; n (valid paired): converged structures with valid pre- and post-minimization MolProbity data.***

**Table 7.** Mean MolProbity stereochemical quality metrics for all structures with valid paired pre- and post-minimization measurements, including non-converged runs.

| **Metric** | **MP_257 Pre** | **MP_257 Post** | **MP16 Pre** | **MP16 Post** | **SOLO Pre** | **SOLO Post** |
|---|---|---|---|---|---|---|
| n (valid paired) | 228 | 228 | 14 | 14 | 19 | 19 |
| MolProbity Score | 3.05 | 2.13 | 2.63 | 1.90 | 3.38 | 2.13 |
| Clashscore | 29.40 | 116.74 | 33.96 | 118.85 | 32.70 | 67.95 |
| Ramachandran Favored (%) | 45.68 | 76.33 | 92.09 | 84.69 | 51.68 | 81.23 |
| Ramachandran Outlier (%) | 31.30 | 3.96 | 4.56 | 0.00 | 33.65 | 7.48 |

***MP\_257: ModPep\_257 dataset; MP16: ModPep\_16 dataset; SOLO: PEPSOLO\_23 dataset; Pre: before MACE-OFF23 minimization; Post: after MACE-OFF23 minimization; n (valid paired): structures with valid pre- and post-minimization MolProbity data, including converged and non-converged runs.***

#### 3.4.3 Structural Drift

The structural drift induced by MACE-OFF23 minimization was quantified as the heavy-atom RMSD between pre- and post-minimization structures, computed independently of the experimental reference. For converged structures (Table 8), the mean heavy-atom drift was 0.685 Å (ModPep_257), 0.625 Å (ModPep_16), and 0.807 Å (PEPSOLO_23). These relatively small mean values indicate that, among converged structures, MACE-OFF23 generally produced localized coordinate refinement rather than extensive global structural displacement. When non-converged structures were included (Table 8), mean drift values increased substantially (ModPep_257: 1.918 Å; ModPep_16: 1.996 Å; PEPSOLO_23: 1.793 Å), reflecting larger atomic displacements among some nonconverged max_steps structures. Detailed parameters for the MACE-OFF23 minimization runs, including convergence status and energy deltas for each individual peptide, are reported in Supplementary Tables S13-S15.

**Table 8.**
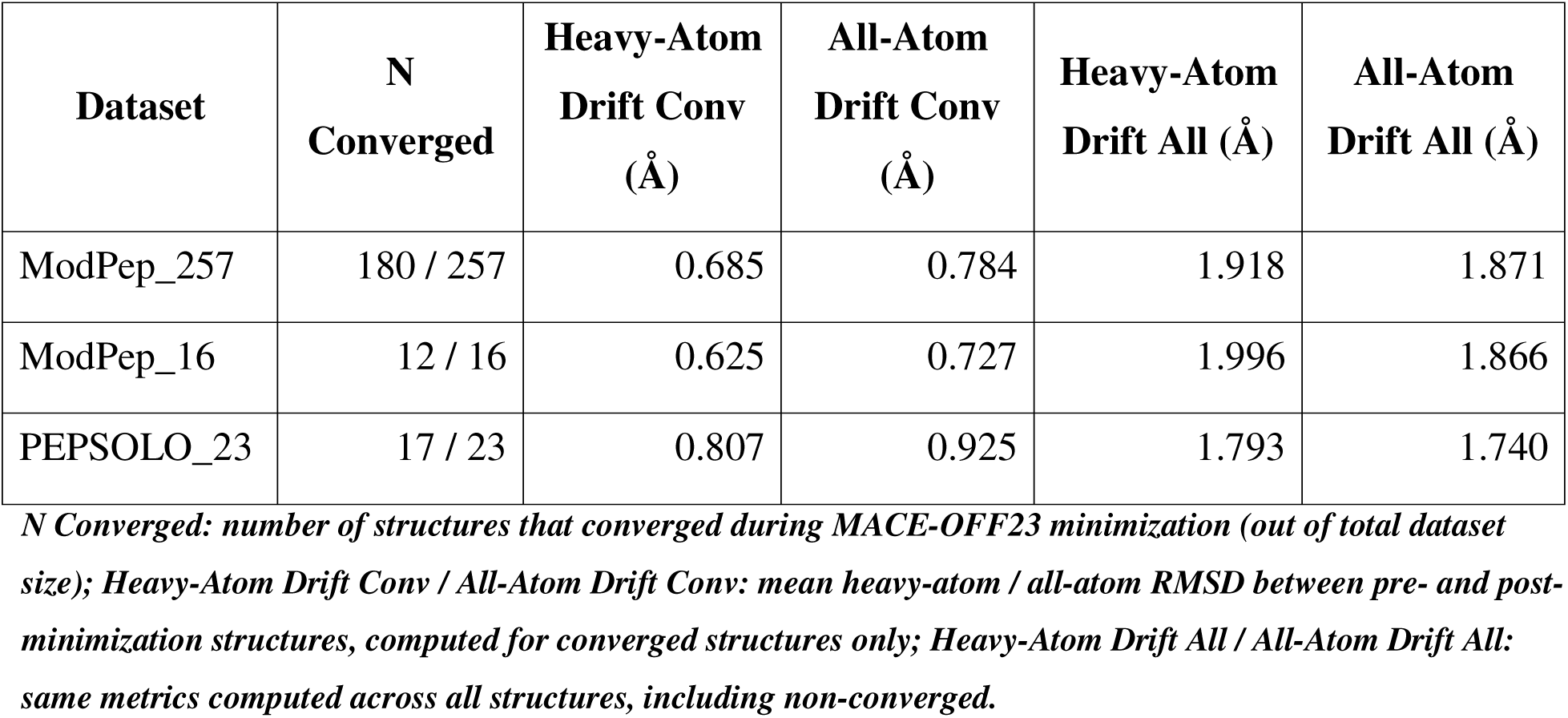
Structural drift upon MACE-OFF23 energy minimization.

## 4. Discussion

### 4.1 Summary

Alpha-Mod addresses a critical gap in computational prediction of chemically modified peptides by offering a method that is both accurate and computationally accessible. By employing a divide-and-conquer strategy, backbone prediction via AF2 or ESMFold, NCAA conformer generation via ET-Flow, Kabsch-based structural stitching, and MACE-OFF23 refinement, Alpha-Mod achieves competitive or superior performance relative to state-of-the-art models including AF3, PEPstrMOD, and PEPstrMOD2 while requiring substantially less computational resources. Because Alpha-Mod relies on AF2 for backbone prediction, it inherits both the strengths and limitations of that model, as reflected in the variation in performance observed across the three benchmarking datasets.

### 4.2 Performance on ModPep_257

On ModPep_257 (n = 257), Alpha-Mod outperformed both AF3 and PEPstrMOD on all structural accuracy metrics, achieving a mean Cα-RMSD of 3.65 Å compared to 4.07 Å (AF3) and 4.12 Å (PEPstrMOD), representing approximately 10% improvement over AF3. This suggests that modeling NCAAs in isolation is an effective strategy when the backbone structure is accurately predicted. Alpha-Mod performed slightly worse than PEPstrMOD2 post-minimisation (Cα-RMSD of 3.28 Å). The secondary structure recovery gap of Alpha-Mod Q3 95.44% versus AF3 Q3 74.12% likely reflects the stronger performance of AF2 on peptides with regular secondary structure content in this dataset.

On ModPep_257, 180 of 257 structures (70.0%) converged during MACE-OFF23 minimization. The converged subset had lower mean RMSD values than the complete dataset (Cα-RMSD: 3.65 Å → 3.05 Å; all-atom RMSD: 4.30 Å → 3.70 Å), suggesting that failures in minimization are associated with either poor initial backbone prediction quality or with specific modifications that do not integrate cleanly via the Kabsch stitching approach.

**Figure 6:**
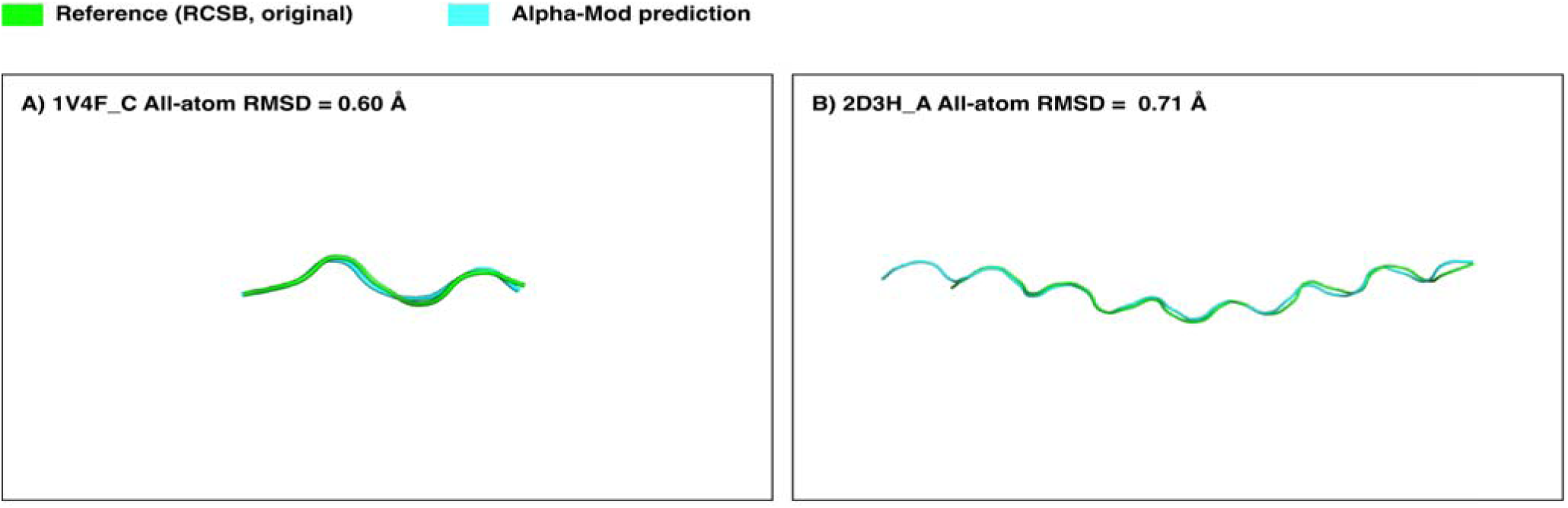
Structural alignment of Alpha-Mod predicted peptide (1V4F_C, 2D3H_A) backbones (cyan) against reference structures (green). Values shown are all-atom RMSD (Å) between predicted and reference structures.

### 4.3 Performance on ModPep_16

On ModPep_16 (n = 16), which was curated to contain peptides with high regular secondary structure content, Alpha-Mod (Cα-RMSD of 2.40 Å) substantially outperformed vacuum minimised PEPstrMOD (Cα-RMSD of 4.78 Å) and performed worse than vacuum-minimised PEPstrMOD2 (Cα-RMSD of 1.78 Å), consistent with the observation that Alpha-Mod performs particularly well when backbone conformation is well-defined.

The lower-than-expected Q3 score on ModPep_16 (70.60%) was driven primarily by a single outlier entry (PDB: 1TKQ), which contains six D-amino acid residues. Because AF2 assumes L-amino acid stereochemistry, the predicted backbone geometry is inconsistent with the mirror-image Ramachandran space required for D-residues, leading to altered hydrogen bonding patterns and reduced secondary structure agreement. Excluding this outlier raises the mean Q3 to 74.41% and Q8 to 68.70%, supporting that Alpha-Mod performs well on standard peptide chemistries.

For the 12 structures that converged during minimization, accuracy improvements were pronounced (Cα-RMSD: 2.40 Å to 1.38 Å; all-atom RMSD: 2.87 Å to 1.79 Å), indicating that MACE-OFF23 refinement is particularly beneficial for structured peptides with well-defined backbone geometry.

**Figure 7:**
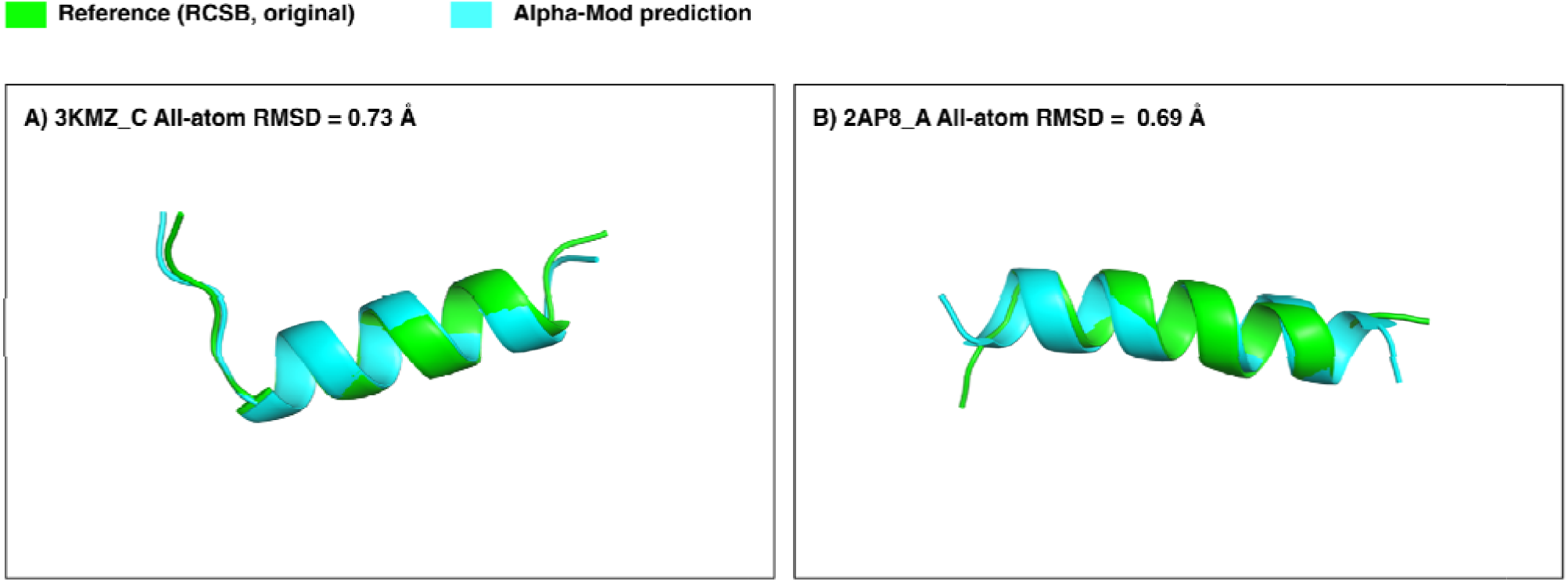
Structural alignment of Alpha-Mod predicted (3KMZ_C, 2AP8_A) peptide backbones (cyan) against reference structures (green). Values shown are all-atom RMSD (Å) between predicted and reference structures.

### 4.4 Performance on PEPSOLO_23

On the newly curated PEPSOLO_23 dataset (n = 23), 21 of 23 structures were determined by solution NMR. Alpha-Mod was consistently outperformed by AF3 on all metrics and so was the case for PEPstrMOD2 (Alpha-Mod Cα-RMSD: 5.66 Å; AF3: 3.35 Å; PEPstrMOD2: 5.82 Å).

This performance gap is consistent with prior observations (Laurents 2022; Mahtha et al. 2026) that AF-based methods generally achieve higher accuracy for X-ray crystallography and cryo-EM structures than for NMR structures, as their training data are predominantly derived from crystallographic entries. Since Alpha-Mod relies on AF2 for backbone prediction, it inherits this structural method bias.

**Figure 8:**
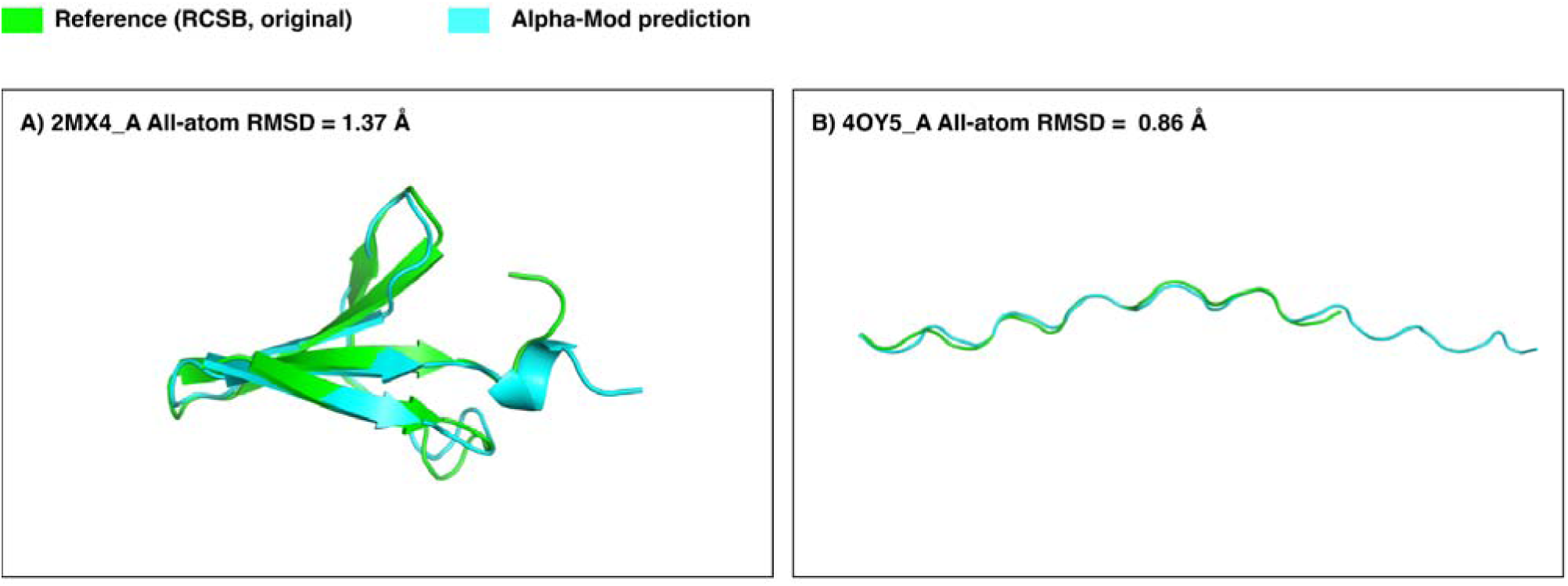
Structural alignment of Alpha-Mod predicted (2MX4_A, 4OY5_A) peptide backbones (cyan) against reference structures (green). Values shown are all-atom RMSD (Å) between predicted and reference structures.

### 4.5 Effect of MACE-OFF23 Energy Minimization

#### 4.5.1 Stereochemical Quality Improvement

MACE-OFF23 minimization consistently improved mean stereochemical quality across all three datasets among converged structures with valid paired pre- and post-minimization measurements. For ModPep_257, ModPep_16, and PEPSOLO_23, respectively, mean clashscores decreased from 31.73 to 2.51, 33.34 to 4.31, and 29.35 to 2.84; mean MolProbity scores improved from 3.14 to 1.23, 2.40 to 1.26, and 3.42 to 1.56; mean Ramachandran favored percentages increased from 42.63% to 90.30%, 95.05% to 98.81%, and 50.81% to 87.30%; and mean Ramachandran outlier percentages decreased from 32.77% to 1.35%, 2.10% to 0.00%, and 34.89% to 2.22%. These results support the effectiveness of MACE-OFF23 in reducing steric clashes and improving local backbone stereochemistry in converged structures following Kabsch-based stitching.

#### 4.5.2 Structural Drift

For converged structures, mean heavy-atom drift values of 0.63-0.81 Å across datasets demonstrate that MACE-OFF23 operates as a localized refinement method, preserving the global backbone topology provided by AF2 while resolving local geometric irregularities. The combination of minimal structural drift with consistent RMSD improvement and stereochemical quality gains supports the validity of the minimization approach.

#### 4.5.3 Factors Associated with Minimization Nonconvergence

Across the three datasets, 209 of 296 minimization runs converged (70.6%). For the modification-association analysis, repeated PDB-chain targets were counted once, yielding 286 distinct targets, of which 83 did not converge (29.0%). Two-sided Fisher’s exact tests with Holm correction across 19 modification types identified higher non-convergence among targets containing ALY (21/39, 53.8%; adjusted p = 0.0090) and lower non-convergence among targets containing M3L (5/50, 10.0%; adjusted p = 0.0158) or MLY (0/27, 0.0%; adjusted p = 0.0015). HYP and TPO had elevated observed non-convergence rates of 60.0% and 46.5%, respectively, but their associations were not significant after adjustment (adjusted p = 0.0564 and 0.1493). These exploratory associations do not establish the causes of non-convergence (Figure 4B; Supplementary Table S16).

## 5. Conclusion

NCAA-containing peptides are of substantial therapeutic and biotechnological importance, yet their structural characterization by computational methods remains challenging. We present Alpha-Mod, a modular hybrid pipeline that combines AF2 for backbone prediction, ET-Flow for NCAA conformer generation, Kabsch-based structural integration, and energy minimization using MACE-OFF23 MLIP. Alpha-Mod supports a wide range of chemical modifications representable by MAP, SMILES or CCD codes and operates on standard hardware without model retraining.

Benchmarking on three benchmark datasets demonstrates that Alpha-Mod achieves competitive or superior structural accuracy relative to AF3 and PEPstrMOD, and approaches PEPstrMOD2 on structurally regular modified peptides. Unlike PEPstrMOD2, which is limited to pre-parameterized NCAAs, Alpha-Mod can model varied NCAAs. MACE-OFF23 minimization consistently and substantially improves stereochemical quality by removing steric clashes and relaxing unfavorable geometries. Performance is reduced on structurally disordered peptides and NMR-derived structures, consistent with the known limitations of AF2 for these cases. Overall, Alpha-Mod provides a practical and accessible divide-and-conquer framework for NCAA-containing peptide structure prediction and establishes a foundation for further development of efficient modified peptide modeling methods.

## 6. Limitations and Future Directions

A few limitations of Alpha-Mod should be acknowledged. First, the pipeline inherits the sequence-level limitations of AF2, including reduced prediction accuracy for peptides determined by NMR spectroscopy and the inability to accurately model peptides containing D-amino acids. Second, structural integration is currently performed through rigid-body alignment using the Kabsch algorithm. When the geometry of an NCAA differs substantially from that of its parent canonical residue, this substitution can introduce local steric clashes or unfavorable bond geometries that are not always fully resolved during subsequent energy minimization. Third, structural refinement is presently performed in vacuum using the MACE-OFF23(M) MLIP. While MACE-OFF23 achieves near-DFT accuracy for gas-phase and many condensed-phase properties, its purely local architecture (5 Å cutoff) can overpredict water density due to missing explicit long-range interactions. Consequently, the current implementation does not consider the effect of solvent on the conformational preferences of modified peptides under physiological conditions.

Alpha-Mod is currently designed primarily for linear peptides containing residues with an identifiable alpha-amino-acid backbone. Support for a user-defined SMILES depends on successful ET-Flow conformer generation, reliable identification of the peptide-backbone atoms, successful structural integration, and MACE-OFF23 coverage of the constituent elements. The present implementation has not been systematically validated for beta-amino acids, cyclic peptides, disulfide-linked peptides, or residues with substantially altered backbone connectivity. Structures classified as max_steps have not satisfied the force-convergence criterion and should not be interpreted as fully validated minimized predictions.

Future developments will focus on overcoming these limitations by incorporating implicit- or explicit-solvent refinement protocols. In particular, we plan to employ MACE-OFF24(M), which extends the cutoff to 6 Å and incorporates additional training data from SPICE v2 to improve solvation properties, enabling more accurate explicit solvent refinement of the integrated peptide structures. We also aim to develop more flexible integration strategies for structurally divergent NCAAs and extend the framework to support cyclic peptides and disulfide-bonded peptides. Because Alpha-Mod adopts a modular architecture in which backbone prediction, NCAA conformer generation, structural integration, and refinement are independent components, advances in any individual module can be incorporated without redesigning the entire pipeline, providing a flexible foundation for future developments in chemically modified peptide structure prediction.

## 7. Software Availability

Alpha-Mod is publicly available as an open-source repository on GitHub (https://github.com/raghavagps/Alpha-Mod). A Google Colab notebook is included to enable execution of the full pipeline directly in a browser environment without local installation.

## Supplementary Materials

Comprehensive data supporting the findings of this study are available in the accompanying Supplementary File (.xlsx). The workbook contains an introductory “Details” sheet and 16 data sheets presenting peptide sequences, modification positions, convergence statuses, and dataset characteristics for ModPep_257, ModPep_16, and PEPSOLO_23, respectively (Tables S1-S3); per-peptide RMSD-based structural accuracy metrics for Alpha-Mod, PEPstrMOD, PEPstrMOD2, and AlphaFold3 on ModPep_257 (Table S4), followed by Q3 and Q8 secondary structure recovery scores for Alpha-Mod, PEPstrMOD2, and AlphaFold3 (Table S5); structural accuracy metrics for Alpha-Mod, PEPstrMOD, and PEPstrMOD2 on ModPep_16 (Table S6), followed by secondary structure recovery scores for Alpha-Mod and PEPstrMOD2 (Table S7); structural accuracy metrics for Alpha-Mod, AlphaFold3, and PEPstrMOD2 on PEPSOLO_23 (Table S8), followed by secondary structure recovery scores for these methods (Table S9); pre- and post-minimization MolProbity stereochemical quality metrics for ModPep_257, ModPep_16, and PEPSOLO_23, respectively (Tables S10-S12); minimization run details, including convergence status, optimization steps, energies, execution times, and structural drift for these three datasets, respectively (Tables S13-S15); and modification-specific minimization non-convergence counts and rates, with two-sided Fisher’s exact test results and Holm-adjusted p-values across 19 modification types (Table S16).

## CRediT authorship contribution statement

All the authors contributed equally to this work.

## Acknowledgements

Authors are thankful to the University Grants Commission (UGC) for fellowships and financial support and the Department of Computational Biology, IIITD New Delhi, for infrastructure and facilities.

## Data Availability Statement

All the datasets used in this study are available at the “Alpha-Mod” GitHub repository, https://github.com/raghavagps/Alpha-Mod.

## Abbreviations

AF: AlphaFold
AF2: AlphaFold2
AF3: AlphaFold3
CAA: Canonical Amino Acids
CCD: Chemical Component Dictionary
DFT: Density Functional Theory
DL: Deep Learning
DSSP: Dictionary of Secondary Structure of Proteins
MD: Molecular Dynamics
MLIP: Machine Learning Interatomic Potential
MSA: Multiple Sequence Alignment
NCAA: Non-Canonical Amino Acid
NMR: Nuclear Magnetic Resonance
PDB: Protein Data Bank
PTM: Post-Translational Modification
RMSD: Root Mean Square Deviation
SS: Secondary Structure
UNAA: Unnatural Amino Acid

